# BrainSync Transform Improves Effect Size and Statistical Power in rs-fMRI Analysis of CCI Model-based TBI in Rodents

**DOI:** 10.64898/2026.12.14.705934

**Authors:** Anand A. Joshi, Neil G. Harris, Richard M. Leahy, David W. Shattuck

## Abstract

Resting-state functional MRI (rs-fMRI) is an important technique in the investigation of preclinical models of traumatic brain injury (TBI) because it can provide insights into injury-induced changes in brain networks. In preclinical studies, it is important that analysis methodology is designed to optimize effect size and statistical power to minimize the number of subjects required. We evaluated the BrainSync Transform using 7-Tesla rs-fMRI data from nine rats subjected to controlled cortical impact (CCI) and 14 sham controls, imaged 7 and 28 days after injury or sham surgery. We compared BrainSync-based functional distances with connectivity profile and node degree distances in a day-7 injury-versus-sham analysis and a paired day-7 to day-28 analysis of injured rats. BrainSync yielded larger absolute effect sizes than both alternative methods in 60 of 83 regions of interest (ROIs) at day 7. After false discovery rate correction, BrainSync detected group differences in 34 of those 60 ROIs; none of the methods detected corrected group differences in the other 23 ROIs. Estimated statistical power exceeded 0.8 in 25 ROIs for BrainSync, 6 ROIs for connectivity profile, and no ROIs for node degree. In a longitudinal analysis, no ROIs survived FDR correction, though exploratory comparisons suggested decreases in BrainSync distance to the sham reference in thalamic and hippocampal regions from day 7 to day 28, suggesting recovery in these areas. The cross-sectional results support the use of BrainSync-based functional distance in rodent fMRI studies, with the higher estimated power suggesting that using BrainSync could reduce the number of animals required in future rs-fMRI studies.

## 1 Introduction

Traumatic brain injury (TBI) induces complex changes in the structural and functional connectivity of the brain. TBI is a widely heterogeneous condition, which ranges in severity from mild injuries with rapidly resolving symptoms to fatal injuries. TBI is the most common cause of death and major disability in people under 40 years of age (Marklund, 2016). Worldwide, 10 million deaths and/or hospitalizations annually are directly attributable to TBI, and an estimated 57 million people have experienced such a brain injury (Langlois et al., 2006; Marklund, 2016). Survivors often suffer from persisting cognitive deficits, impaired motor function, depression, and personality changes (Chamberlain, 2006; Salmond & Sahakian, 2005). TBI produces a complex process of structural damage and functional deficits that are caused by both primary and secondary injury mechanisms (Cernak, 2005; Davis, 2000). Primary injury is the result of the immediate mechanical disruption of brain tissue that occurs at the time of exposure to external force and includes contusion, damage to blood vessels (hemorrhage), and axonal shear, in which axons are stretched and torn (Bramlett & Dietrich, 2007; Gaetz, 2004). Secondary injury evolves over minutes to months after primary injury and is the result of cascades of metabolic, cellular, and molecular events that ultimately lead to brain cell death, tissue damage, and atrophy. Acute cell death and delayed apoptosis lead to functional deficits after TBI. Even mild TBI without notable cell death can lead to cognitive deficits, which have been observed in humans (Arciniegas et al., 2002; McInnes et al., 2017), rodents (Rubovitch et al., 2011), and other animal models (Browne et al., 2011). These findings suggest that multi-focal axonal and myelin abnormalities also contribute to post-traumatic cognitive impairment.

Animal models of TBI, such as the Controlled Cortical Impact (CCI) model, are instrumental for understanding the pathophysiology and recovery trajectory of brain injury in a controlled environment. The CCI model avoids the high heterogeneity often seen in clinical human populations (Harris, Verley, Gutman, et al., 2016). TBI results in a dynamic reorganization of functional networks, characterized not only by the expected loss of connectivity in perilesional areas but also by widespread hyperconnectivity in remote regions (Harris, Verley, Gutman, et al., 2016). These findings underscore that functional recovery and compensatory plasticity involve complex, bi-directional alterations in network topology that can be non-invasively monitored using translational imaging techniques (Harris, Verley, Gutman, et al., 2016; Kislik et al., 2025).

Resting-state functional MRI (rs-fMRI) provides a powerful approach for understanding brain connectivity and has become a prominent method for investigating disease models and neurological and psychological conditions (Lee et al., 2013). The potential for rs-fMRI as a tool for following dynamic changes in functional organization after stroke has been demonstrated both clinically (Wang et al., 2010) and in experimental models (Krook-Magnuson et al., 2014; Van Meer et al., 2010). In experimental TBI studies, rs-fMRI offers advantages over task-based fMRI by providing unbiased whole-brain markers for tracking change in brain circuitry over time (Harris, Verley, Gutman, et al., 2016). However, rs-fMRI suffers from low statistical power when performing whole-brain analysis, making detection of network deficits after clinical brain injury, especially mild TBI, challenging. Heterogeneity across subjects also contributes substantially to low statistical power in TBI studies.

The rs-fMRI signal is a multivariate descriptor representing spontaneous brain activity, and it is not directly comparable across subjects. We developed the BrainSync Transform method (Joshi et al., 2017, 2018), which computes an orthogonal transform between time-series data for two or more subjects, to address this issue. The BrainSync Transform computes an orthogonal matrix that minimizes the Frobenius norm of the difference between two time-series matrices, providing a unique temporal alignment between anatomically homologous points in the brain (Joshi et al., 2018). This, in turn, enables comparison of functional data at corresponding points in the brain across subjects. While this transform has been used for human brain studies (e.g., Akrami et al., 2019; Gao et al., 2021; Li et al., 2021, 2023; Liu et al., 2023), it has not previously been applied to rodent rs-fMRI.

In the present work, we applied the BrainSync Transform in a study of a controlled cortical impact (CCI) model of trauma, where achieving high statistical power is very important. We compare its results with those of conventional methods of analysis to investigate potential improvements in the detection of trauma-related changes in brain connectivity. Specifically, we compare rs-fMRI analysis using the BrainSync-based functional distance with rs-fMRI analysis based on node degree (Rubinov & Sporns, 2010) and connectivity profile (Johansen-Berg et al., 2004), which are widely-used techniques for analyzing functional connectivity. BrainSync has not previously been compared directly with these methods.

## 2 Methods

We compared three ROI-based methods for analyzing functional connectivity by processing rs-fMRI data acquired from TBI and sham control rats. The data were collected as part of a previous study (Paydar & Harris, 2023), during which the imaging data were processed using an established pipeline (Harris, Verley, Gutman, et al., 2016; Verley et al., 2018). We briefly summarize relevant aspects of the source data in Sec. 2.1. For the present study, we analyzed measures derived from the data: (a) node degree, (b) connectivity profile, and (c) BrainSync distance. We then performed statistical analysis to compare the results across the methods.

### 2.1 Source Data

#### 2.1.1 Ethics Statement

The MRI data used in this study were acquired previously in a separate study (Paydar & Harris, 2023). All study protocols followed the Public Health Service Policy on Humane Care and Use of Laboratory Animals and were approved by the Chancellor’s Animal Research Committee, University of California, Los Angeles (UCLA).

#### 2.1.2 Experimental Setup

As part of the previous study (Paydar & Harris, 2023), twenty-three male Sprague-Dawley rats, aged 12-16 weeks and weighing 250-300 g, were randomly assigned to either controlled cortical impact injury (N = 9) or sham surgery (N = 14). Sham rats received anesthesia and scalp incision only (Paydar & Harris, 2023). CCI and sham animals underwent fMRI scans one and four weeks post-injury, one hour after receiving an intraparenchymal injection of either muscimol (N = 9) or artificial cerebrospinal fluid (aCSF) vehicle (N = 14) into the homotopic contralesional cortex. Our previous studies using this model have demonstrated no long-term effects of muscimol or vehicle injections on forelimb function or gray matter volume loss (Verley et al., 2018). Prior to surgery, rats were housed two per cage. Following CCI or sham surgery, all animals were housed individually in standard shoe-box cages with ad libitum access to water and food. All animals were maintained on a 12:12-hour light/dark cycle in the vivarium.

A moderate controlled cortical impact injury was induced in the CCI group according to previously established protocols (Harris, Verley, Gutman, et al., 2016). Briefly, each rat was anesthetized with isoflurane (5% induction, 2% maintenance) in oxygen (1 L/min) while its head was secured in a stereotactic frame and body temperature maintained using a temperature-controlled blanket. A 5 mm craniotomy was centered over the left forelimb sensorimotor cortex at 0.5 mm anterior to Bregma and 3.5 mm left-lateral to the sagittal midline, according to Paxinos and Watson atlas coordinates (Paxinos & Watson, 2006). The impact was delivered through the craniotomy using a pneumatic pressure system with a 4 mm diameter metal impactor tip (20 psi; 2 mm depth below dura; 250 ms dwell time). The craniotomy defect was then sealed with Kwik-Sil silicone adhesive.

Following CCI, an in-dwelling cannula (Plastics1, Inc., Roanoke, VA) was implanted into the right homotopic primary sensory forelimb (S1FL) cortex (0.5 mm AP, 4 mm lateral to the sagittal suture, again according to Paxinos and Watson (2006) atlas coordinates). The cannula was secured to the skull with dental cement, with the tip positioned 1.5 mm deep within the S1FL cortex. To minimize heat damage during drilling, the skull was continuously cooled with sterile saline.

#### 2.1.3 MRI Data Acquisition

Resting-state fMRI data were collected at 7 days and 28 days post-contusion injury. A 7-Tesla, Bruker Console, Oxford magnet with Bruker ‘rat S116’ gradients (400 mT/m), a birdcage transmit coil, and a receive-only surface coil were used to acquire data. On day 7, one hour after the end of vehicle (aCSF) or muscimol infusion, rats were sedated with dexmedetomidine (intravenous bolus, 0.05 mg/kg, then continuous subcutaneous infusion at 0.1 mg/kg/h) and controlled for temperature and monitored for respiratory rate. Anatomical T2-weighted Rapid-Relaxation-with-Enhancement (RARE) image data were acquired with 50 *×* 0.5 mm slices, 128 *×* 128 in a 35 *×* 35 mm field-of-view; TR/TE = 5000 ms/60 ms, RARE factor 8. rs-fMRI, single-shot, echo-planar, gradient echo data were acquired with a 128 *×* 64, read x phase data matrix in a 30 *×* 30 mm field of view, and with 14 *×* 0.75 mm slices, repetition/echo time (TR/TE) = 2000/30 ms, 90° flip angle, for a period of 15 mins (450 volumes). The scanning process was repeated at day 28.

#### 2.1.4 MRI Preprocessing

The preprocessing pipeline used here was developed as part of a prior study by Verley et al. (2018). The MRI data were processed using an in-house Python-based pipeline that incorporated command-line software from established packages including FMRIB Software Library (FSL; Jenkinson et al., 2012), Advanced Normalization Tools (ANTS; Avants et al., 2009), and Rapid Automatic Tissue Segmentation (RATS) for rodent brain extraction (Harris, Verley, Gutman, et al., 2016; Oguz et al., 2014; Verley et al., 2018). Processing of rs-fMRI data involved a sequence of steps that included: slice timing correction, motion rectification, brain extraction, and segmentation into grey matter, white matter, and cerebrospinal fluid (CSF) for exclusion of voxels containing CSF. Additional steps included regression of six movement parameters, application of 0.8 mm Gaussian smoothing, band-pass filtering (0.01–0.25 Hz), registration to anatomical data, and alignment to a rodent brain atlas.

For this analysis, we used the study-specific anatomical parcellation from prior work. The parcellation follows the composite atlas approach described by Harris, Verley, Gutman, and Sutton (2016), combining cortical labels from Valdés-Hernández et al. (2011) with subcortical labels and in-house delineations based on Paxinos and Watson (2006). The version used here has 83 labeled regions, including primary motor and forelimb somatosensory cortex in both hemispheres, as well as subcortical regions and white matter tracts.

### 2.2 ROI-based Analysis

We performed three ROI-based analyses, each of which was based on a specific feature extracted from the rs-fMRI data. These three features were node degree, connectivity profile, and BrainSync distance. All three methods used the same 83 regions of interest (ROIs). We averaged the fMRI signal within each ROI, centered the resulting time series, and scaled it to unit norm. Node degree and connectivity profile measures are both based on analysis of a connectivity matrix. We thus computed the functional correlation matrix by calculating the Pearson correlation of the averaged rs-fMRI signals for each pair of ROIs: *W* = *{w*_*i,j*_*}*, where *w*_*i,j*_ is the Pearson correlation coefficient computed between ROIs *i* and *j*.

#### 2.2.1 Node Degree

We computed weighted node degree (Rubinov & Sporns, 2010) for each ROI by summing the corresponding row of the Pearson correlation matrix: *n*_*i*_ = Σ _*j*_ *w*_*i,j*_. We measured its squared deviation from the mean node degree for that ROI in the 7-day sham group. The implementation repeats each scalar degree across *M* entries, where *M* is the number of analyzed ROIs, before summing squared differences. This scales each squared deviation by the same factor *M*.

#### 2.2.2 Connectivity Profile

We considered each row of the correlation matrix as a connectivity profile. We computed the average FC matrix 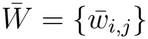 across the 7-day sham subjects. For each subject *k* and ROI *i*, we computed the squared Euclidean distance between the subject’s connectivity profile and the corresponding reference profile:

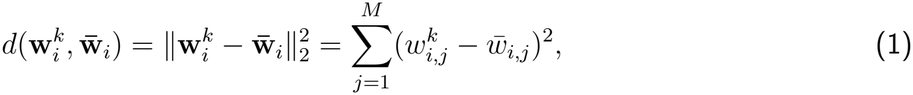

where 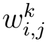 is the correlation between ROI *i* and ROI *j* for subject *k*, and *M* is the total number of ROIs.

#### 2.2.3 BrainSync Distance

We applied the Group BrainSync method (Akrami et al., 2019) to the fMRI data acquired from the 14 sham subjects at 7-days post-surgery to create a *functional group atlas*. Because resting-state fMRI signals are spontaneous and inherently asynchronous across individuals, standard averaging of time-series cancels out the signal. Group BrainSync overcomes this by finding an orthogonal transformation that temporally aligns the data across subjects to a common frame while preserving their individual connectivity structure. This synchronization enabled us to average the aligned time-series across the sham subjects, creating the functional group atlas. This atlas serves as a high-SNR normative reference for “normal” functional dynamics, capturing the shared spatiotemporal organization of the healthy brain (Joshi et al., 2018).

For the remaining group and time-point combinations, we aligned each subject’s data to the functional group atlas using BrainSync. We computed the squared Euclidean distance between each subject’s aligned time series and the atlas for each ROI.

### 2.3 Statistical Comparison

Due to the limited sample sizes typical of rodent neuroimaging studies and the inherently non-normal, bounded distribution of distance-based functional metrics, we applied nonparametric statistical methods for all group-level comparisons. Nonparametric tests provide a robust approach that does not rely on the assumption of Gaussian data distributions, thereby minimizing the potential influence of outliers in functional neuroimaging (Nichols & Holmes, 2002). Following ROI-based analysis using each feature described above, we compared the performance of the three methods using effect size, statistical power, and statistical group differences. We selected these evaluation criteria because they reflect the impact of method selection on sensitivity to differences. In the context of preclinical studies, such as the present TBI study, improvements in sensitivity translate to potential reductions in the number of specimens required for a study or the ability to detect more subtle effects.

#### Effect Size

To avoid parametric assumptions given the limited data set, we applied nonparametric effect size metrics to the ROI-wise comparisons. For the 7-day TBI-versus-sham comparisons, we calculated Cliff’s Delta (Cliff, 1993), which quantifies how often distances in one cohort exceed those in the other. Values range from *−*1 to 1: zero indicates no net dominance between cohorts, while values near either endpoint indicate strong dominance by one cohort. For paired comparisons from 7 to 28 days post-injury, we calculated the Wilcoxon effect size using the matched-pairs rank-biserial correlation (Kerby, 2014), which summarizes the direction and balance of within-subject changes.

#### Statistical Power

Given the non-normal distribution of the data and the use of nonparametric statistics, we conducted a post-hoc empirical power analysis using a bootstrap resampling approach. We estimated statistical power independently for each Region of Interest (ROI) using the Mann-Whitney U test (Mann & Whitney, 1947) to evaluate the probability of detecting a true effect.

For each regional comparison, we iteratively simulated 1,000 independent bootstrap datasets. In each iteration, samples were generated by randomly sampling with replacement from within each separate group (drawing the simulated injury sample exclusively from the original injury subjects and the simulated sham sample exclusively from the original sham subjects). This within-group resampling approach ensured that the original sample size and empirical data distribution for each individual group were maintained. A two-sided Mann-Whitney U test was then performed on these bootstrapped samples to determine statistical significance.

The statistical power for each ROI was defined as the proportion of the 1,000 simulations that successfully rejected the null hypothesis at a pre-specified significance level of *α* = 0.05. This empirical approach provides a robust, data-driven estimation of power without relying on parametric assumptions.

#### Statistical group differences

For each of the measures described in Sec. 2.2, we performed two-sided Mann-Whitney U tests (Mann & Whitney, 1947) to compare the TBI and sham cohorts at 7 days post-injury. In injured rats, we used one-sided Wilcoxon signed-rank tests (Wilcoxon, 1945) to test for decreases and increases in distance to the reference from day 7 to day 28. For each measure and contrast, we applied false discovery rate (FDR) correction across all 83 ROIs (Benjamini & Hochberg, 1995).

## 3 Results

### BrainSync Functional Distance

Figure 1 shows the average BrainSync functional distances between the functional group atlas and each of the sham and TBI groups at 7 and 28 days, computed for each ROI. Across ROIs, the 7-day TBI group had the largest mean distance, with the largest regional distance in the left cortex near the impact site. The mean distance in the injured group was lower at day 28, and the 7-day sham group had the smallest mean distance. Supplemental Fig. S1 shows within-group connectivity profile variability, and Supplemental Fig. S2 shows mean-squared deviations of weighted node degree from the 7-day sham mean.

**Figure 1:**
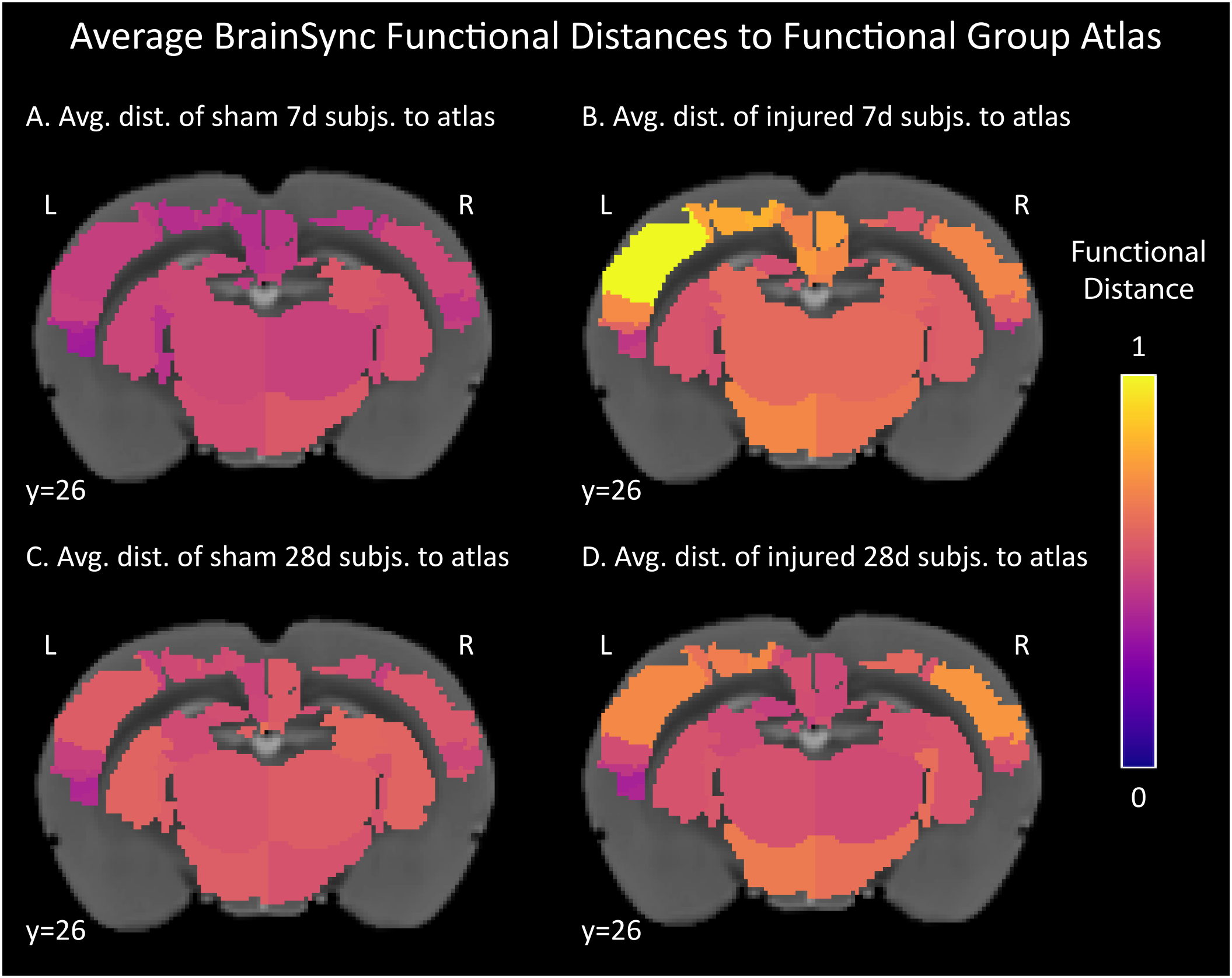
The average BrainSync functional distances between the functional group atlas and each of the sham and TBI groups at 7 and 28 days, computed for each ROI. The controlled cortical impact targeted the left forelimb sensorimotor cortex (near the yellow region in panel B). On average across ROIs, the smallest distances are observed for the 7-day sham subjects, followed by the 28-day sham subjects. The highest BrainSync functional distances were observed for the TBI subjects, 7 days after the injury, and were lower at 28 days after TBI.

### Effect size

As illustrated in Fig. 2, BrainSync functional distance yielded larger absolute effect sizes than both connectivity profile and node degree in 60 of 83 ROIs. Of the remaining 23 ROIs, connectivity profile had the largest effect size in 17 ROIs and node degree had the largest effect size in 6 ROIs. Averaged across ROIs, the connectivity profile produced the second-largest effect sizes, while node degree produced the smallest.

**Figure 2:**
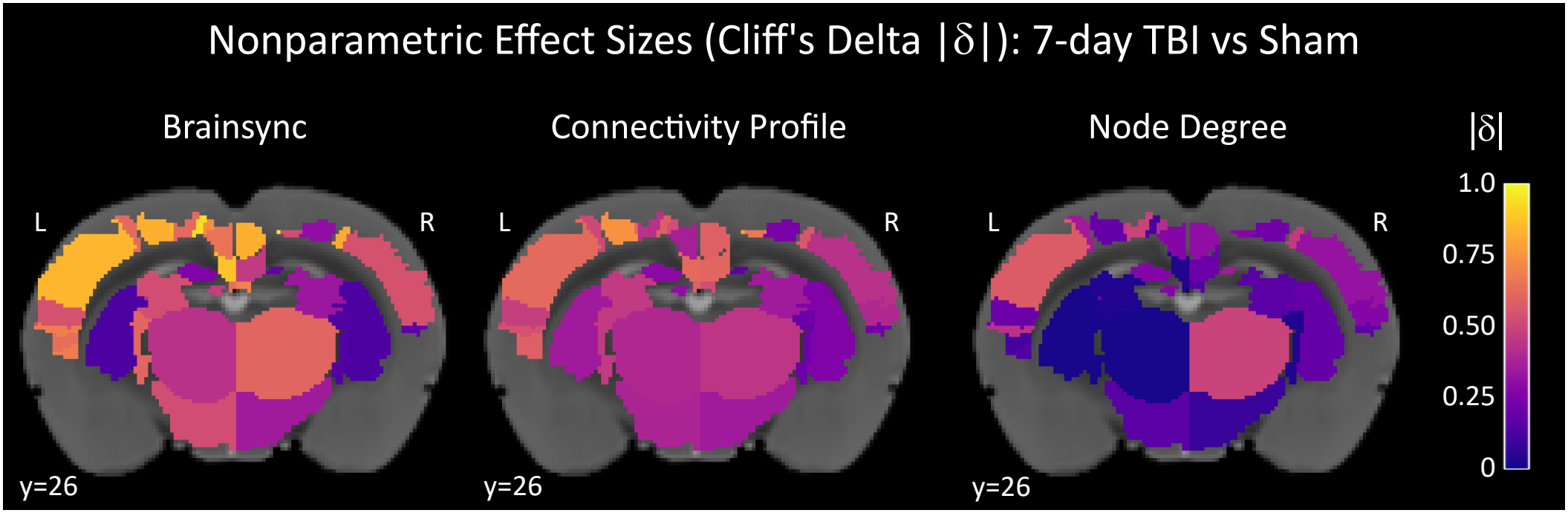
Absolute nonparametric effect sizes (Cliff’s Delta) for functional distances computed using BrainSync, connectivity profile, and node degree for comparing 7-day injury subjects to 7-day sham control subjects. BrainSync shows the largest effects across most ROIs.

### Statistical power

For each analyzed ROI, we estimated statistical power for the Mann-Whitney U test using a simulation-based approach for the three measures, as shown in Fig. 3. BrainSync-based functional distance had the highest estimated power in most ROIs. Estimated power exceeded 0.8 in 25 ROIs for BrainSync, 6 ROIs for connectivity profile, and no ROIs for node degree.

**Figure 3:**
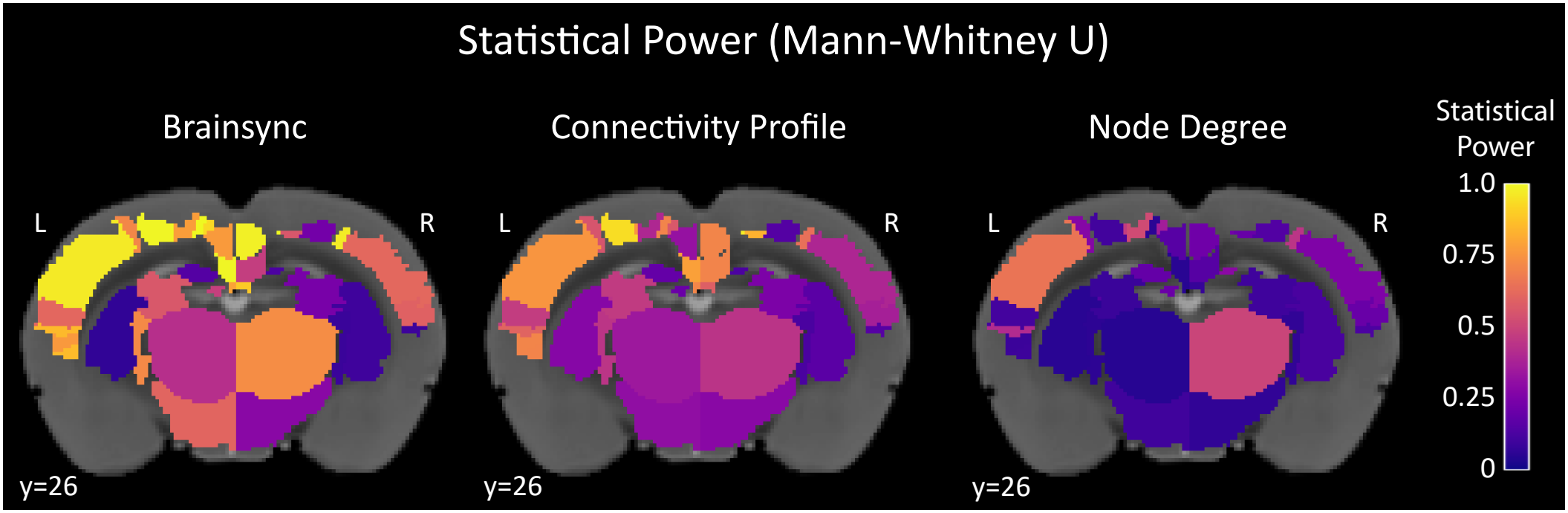
ROI-wise maps of estimated statistical power for the independent Mann-Whitney U test. The spatial maps illustrate the power to detect functional differences between 7-day injury and sham cohorts when using BrainSync connectivity profile, and node degree based functional distances. Estimated power was highest for BrainSync in most ROIs.

### Statistical group differences

The FDR-corrected day-7 comparison detected differences between the injured and sham cohorts in 34 of the 60 ROIs where BrainSync had the largest absolute effect size, including the right ventral pallidum/medial forebrain bundle (FDR-corrected *p* = 0.044). No method detected an FDR-corrected difference in the remaining 23 ROIs. Connectivity profile and node degree analyses produced no ROIs that survived FDR correction (Fig. 4).

**Figure 4:**
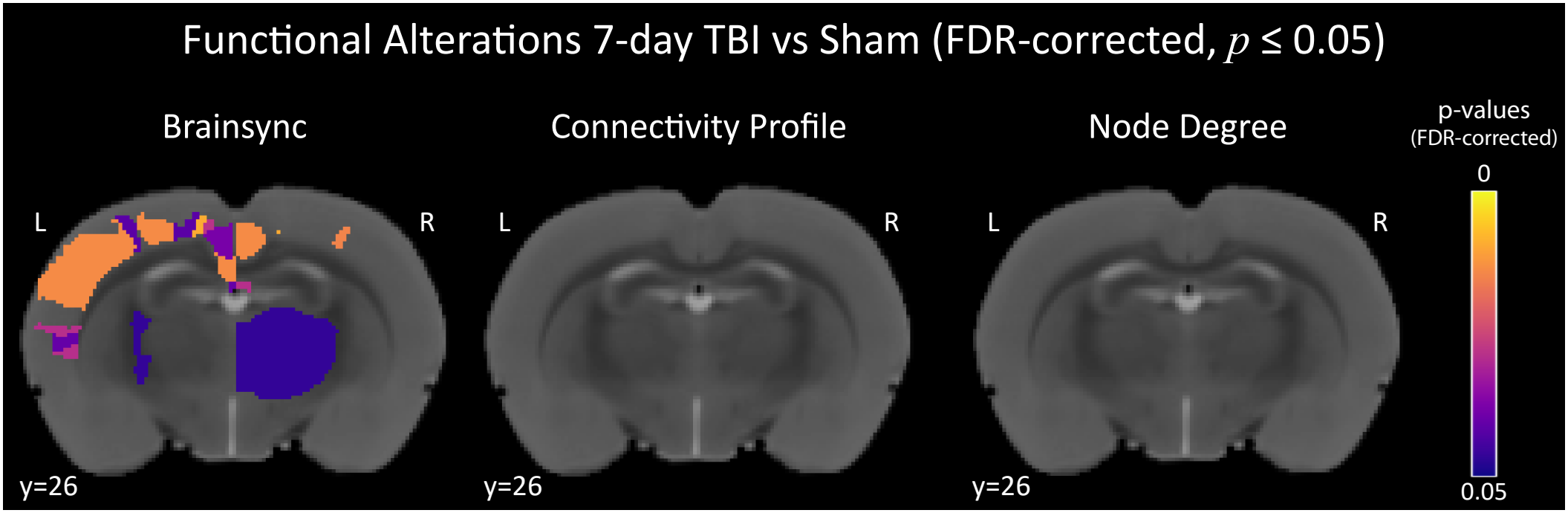
ROI maps illustrating the statistical significance of functional alterations between 7-day TBI and sham cohorts. Color scales represent FDR-corrected *p*-values (*≤* 0.05) for the BrainSync, connectivity profile, and node degree measures. Only the ROI-based functional alterations detected by BrainSync survived FDR correction.

All three panels of Fig. 5 show uncorrected *p*-values (*p ≤* 0.15) for exploratory visualization. Note that Fig. 5A shows the same data as Fig. 4A, but uses a different p-value threshold. Corresponding uncorrected maps for connectivity profile and node degree are shown in Supplemental Figs. S3 and S4.

**Figure 5:**
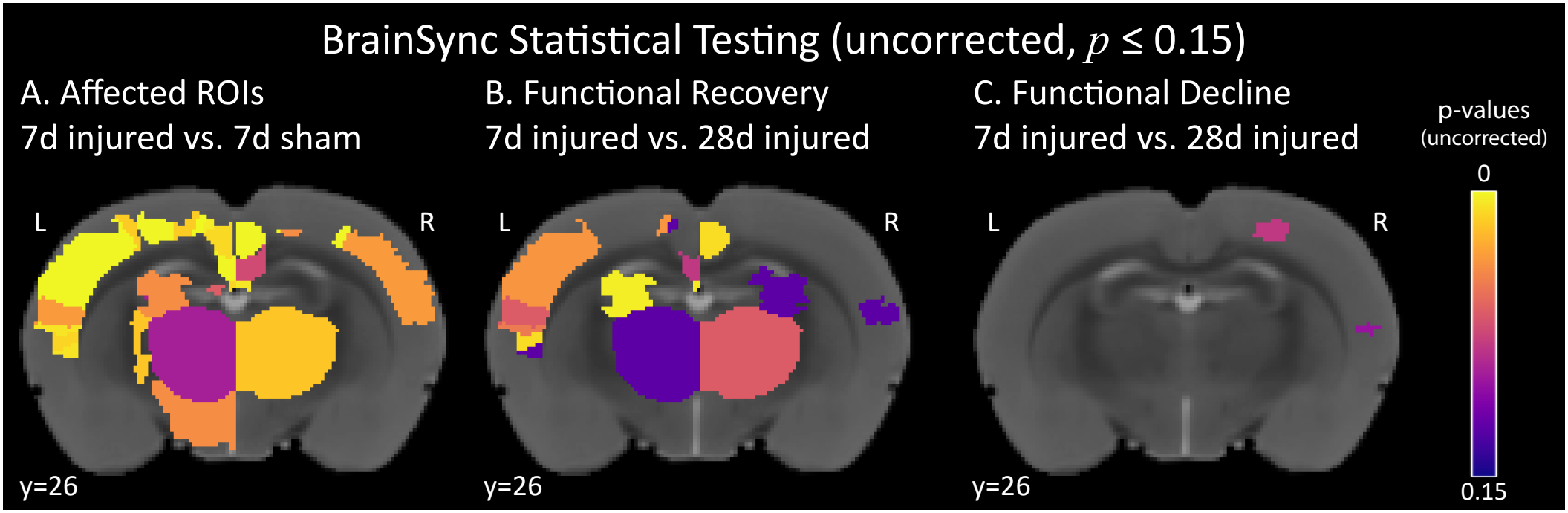
Exploratory BrainSync maps. All panels show uncorrected *p*-values (*p ≤* 0.15). (A) Cross-sectional Mann-Whitney U comparison of 7-day injured and 7-day sham cohorts. Figure 4 shows the FDR-corrected day-7 comparison. (B, C) Longitudinal one-sided Wilcoxon signed-rank tests for decreases and increases in distance from day 7 to day 28, respectively. No longitudinal ROIs survived FDR correction.

The day-7 BrainSync comparison (Fig. 5A) suggests bilateral cortical involvement, with the largest BrainSync distances in the injured hemisphere (Fig. 1B). Figures 5B and 5C show paired decreases and increases, respectively, in BrainSync distance from day 7 to day 28 in the nine injured rats. These change maps suggest functional recovery, especially in thalamic and hippocampal regions.

## 4 Discussion

The connectivity profile functional distance and BrainSync functional distance are test statistics computed from multivariate features, while node degree is a univariate feature. This can potentially explain the superior performance of BrainSync and connectivity-based functional distances compared to the node degree. While node degree is the simplest to calculate and a popular feature, in this study, it was found to be worse than the connectivity feature and the BrainSync feature.

This study focuses on functional changes in the brain post-injury. The bilateral brain changes reported in this study after injury to one brain hemisphere are consistent with previous literature. Altered functional connectivity has been observed in individuals with Traumatic Brain Injury (TBI) in clinical studies (Hillary et al., 2011; Kasahara et al., 2010; Kasahara et al., 2011; Nakamura et al., 2009; Xiao et al., 2015). However, there is a limited number of markers to quantify the change in functional connectivity in experimental models (Holschneider et al., 2013), and notably, very few resting-state functional MRI (rs-fMRI) studies (Harris, Verley, Gutman, et al., 2016) have been conducted in the widely recognized controlled cortical impact (CCI) injury model of TBI that compare and contrast different rs-fMRI based measures.

In the uncorrected longitudinal analysis, BrainSync distance to the sham reference tended to decrease from day 7 to day 28 in thalamic ROIs in both hemispheres and in one left hippocampal ROI. These regions overlap with those in which Harris, Verley, Gutman, et al. (2016) reported time-dependent changes in functional connectivity after CCI. Paydar and Harris (2023) also implicated the bilateral thalamus in the early response to contralesional cortical silencing (temporary suppression of activity in the forelimb cortex opposite the injury). No longitudinal ROIs survived FDR correction.

Future longitudinal studies could reduce the number of comparisons by prespecifying a subset of ROIs based on the injury anatomy or independent data. The expected magnitude and variability of within-animal changes could then guide sample size planning.

The 7-day sham animals contributed to the reference for each method and were also included in the group comparison. This reuse may favor smaller distances in the sham group and affect the estimated effect sizes and power. The bootstrap estimates were based on the observed distances with the reference held fixed. An independent reference cohort would help assess whether these estimates generalize.

## 5 Conclusion

In the day-7 injury-versus-sham comparison, the BrainSync-based functional distance yielded larger absolute effect sizes than both connectivity profile and node degree in 60 of 83 ROIs. Estimated statistical power exceeded 0.8 in 25 ROIs for BrainSync, 6 ROIs for connectivity profile, and no ROIs for node degree. In group comparison of the day-7 injured and sham cohorts, the BrainSync method detected FDR-corrected differences in 34 of the 60 ROIs; no method detected FDR-corrected differences in the remaining 23 ROIs. In longitudinal analysis, no ROIs survived FDR correction; we note that a more targeted study analyzing a smaller set of ROIs might achieve significance. The cross-sectional results support the use of BrainSync-based functional distance in rodent fMRI studies. The higher estimated power suggests that using BrainSync could reduce the number of animals required in future cross-sectional rs-fMRI studies.

## Declaration of the use of AI

We used AI to reword our draft text. AI (or other tools) were used to check spelling and grammar. Specifically, Grammarly and OpenAI Codex were used to assist with proofreading and reviewing the manuscript text. We have reviewed all text and take full responsibility for the final manuscript.

## Data and Code Availability

The source code for BrainSync is released under the GNU General Public License v2.0 only (GPL-2.0-only) and is available from our GitHub repository: https://github.com/MouseSuite/rodfmri.

The MRI data used for this study are available upon reasonable request, which may be sent to the corresponding author. Requests for access will be considered by the relevant coauthors in accordance with necessary data sharing agreements or other institutional requirements.

## Author Contributions

### CRediT authorship contribution statement

**Anand Joshi**: Conceptualization, Data curation, Software, Formal analysis, Funding acquisition, Investigation, Methodology, Validation, Visualization, Writing - original draft, Writing - review & editing; **Neil Harris**: Conceptualization, Data curation, Funding acquisition, Investigation, Methodology, Validation, Writing - original draft, Writing - review & editing; **Richard Leahy**: Conceptualization, Software, Funding acquisition, Methodology, Writing - original draft, Writing - review & editing; **David Shattuck**: Conceptualization, Software, Funding acquisition, Methodology, Validation, Visualization, Writing - original draft, Writing - review & editing.

## Acknowledgments

The authors thank Dr. Afshin Paydar, Department of Neurosurgery, UCLA, for his role in helping to acquire the MRI data used in this project.

## Supplemental Figures

**Figure S1:**
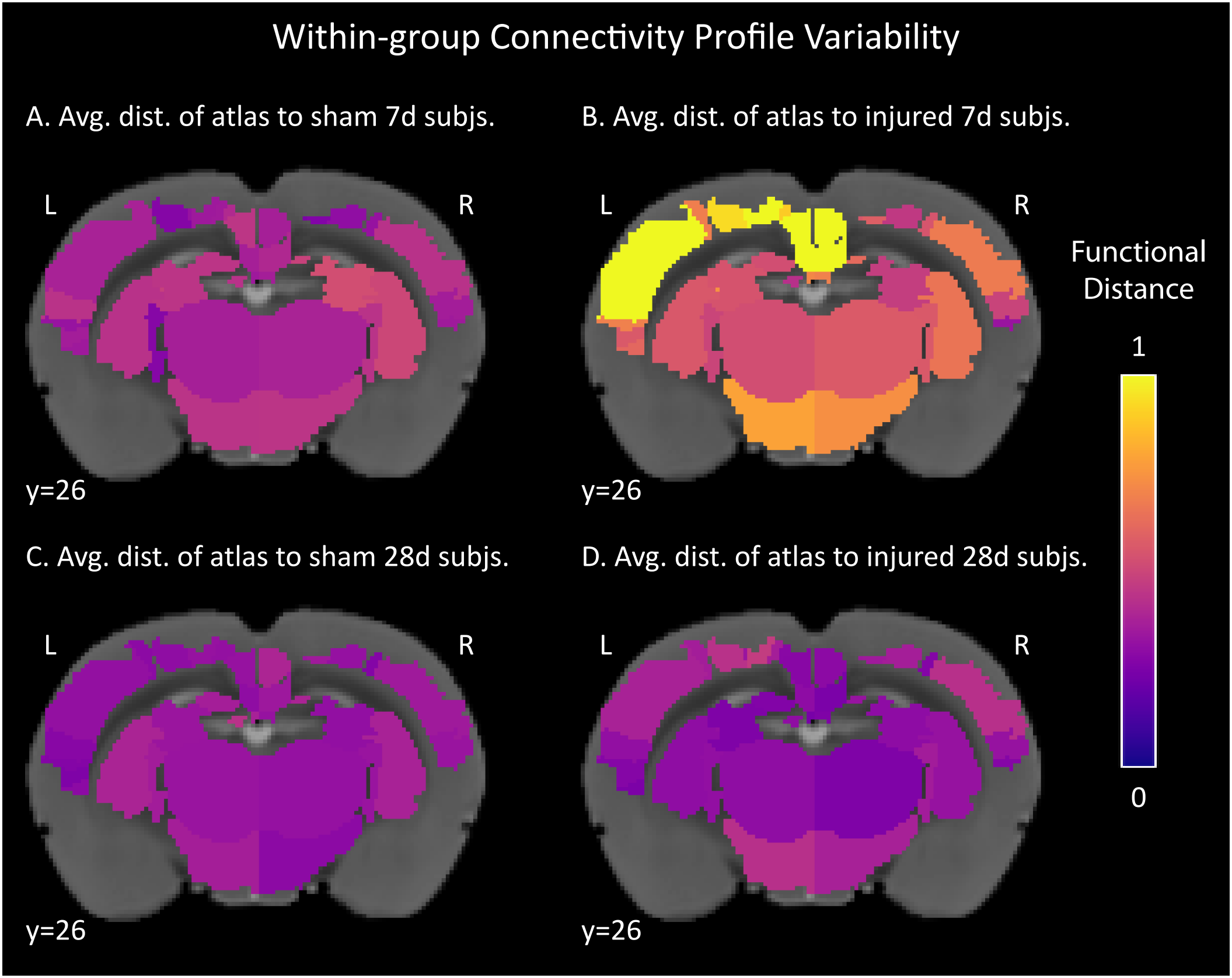
Within-group connectivity profile variability for each ROI. For (A) 7-day sham, (B) 7-day TBI, (C) 28-day sham, and (D) 28-day TBI, squared differences from the group’s mean profile were averaged across profile entries and subjects. Variability was highest in the 7-day TBI group, particularly in the left cortex, and was lower in injured rats at day 28. The shared color scale maps values of 0.05 and above to 1.

**Figure S2:**
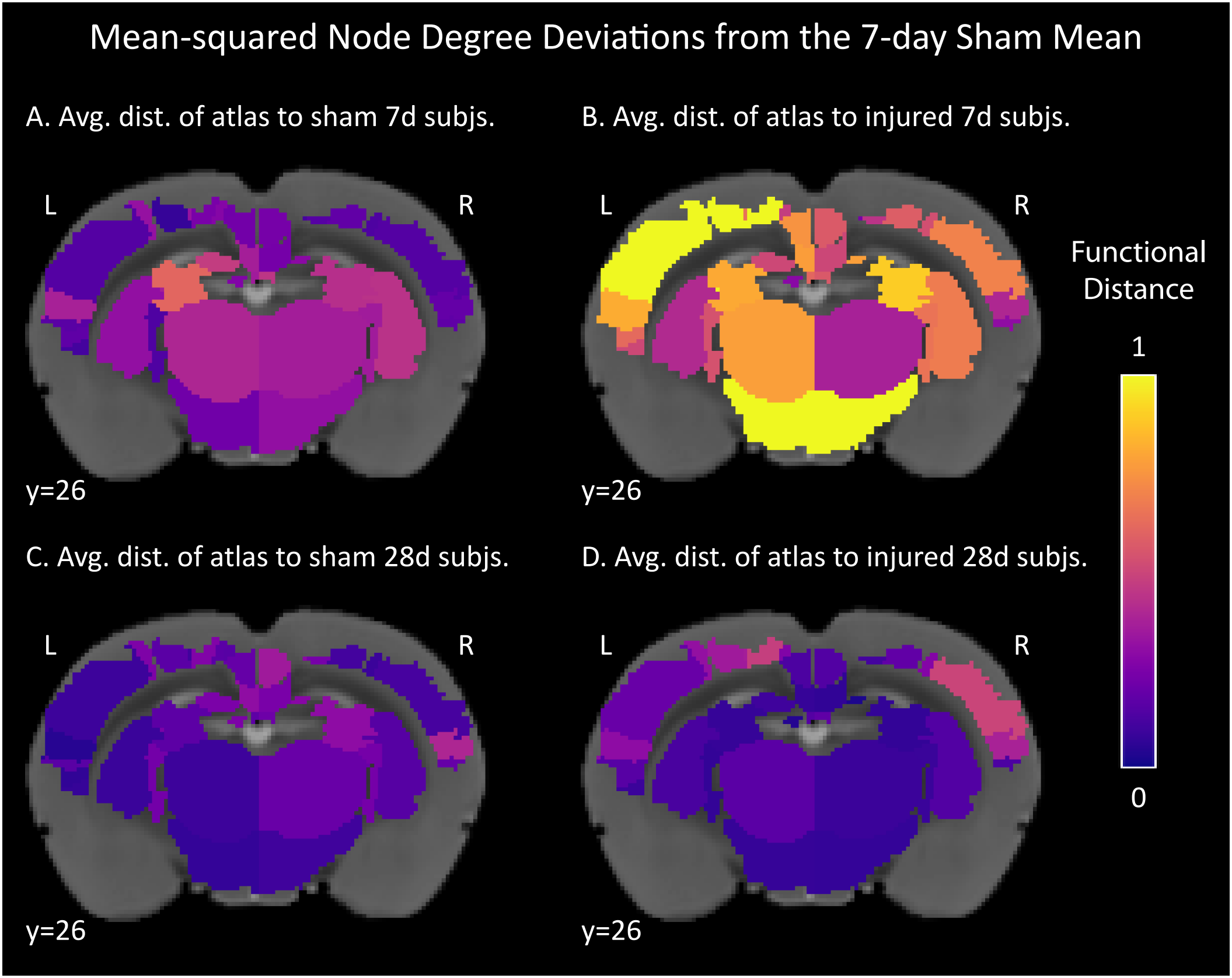
Mean squared deviations of weighted node degree from the 7-day sham mean for each ROI. Panels show (A) 7-day sham, (B) 7-day TBI, (C) 28-day sham, and (D) 28-day TBI. Deviations were largest in the 7-day TBI group, with prominent elevations in left cortical and subcortical regions, and were smaller in injured rats at day 28. The shared color scale maps values of 30 and above to 1.

**Figure S3:**
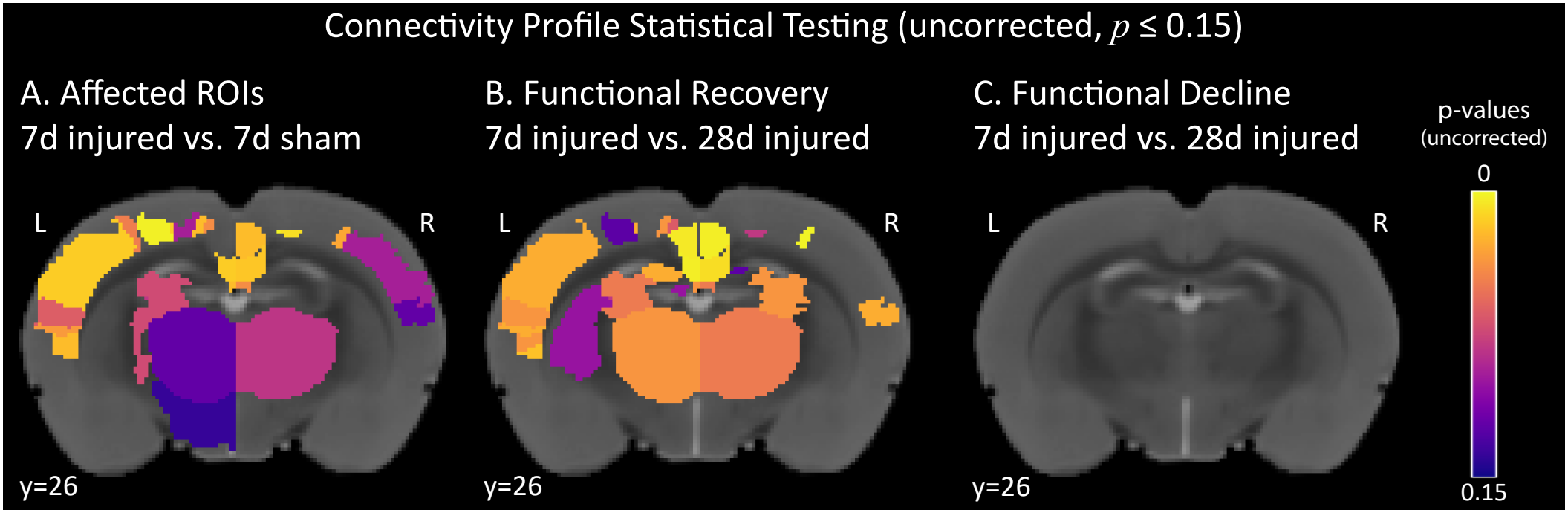
Exploratory ROI-wise maps for connectivity profile showing uncorrected *p*-values up to 0.15. (A) Mann-Whitney U comparison of injury and sham at 7 days. (B, C) One-sided Wilcoxon signed-rank comparisons of 7 and 28 days.

**Figure S4:**
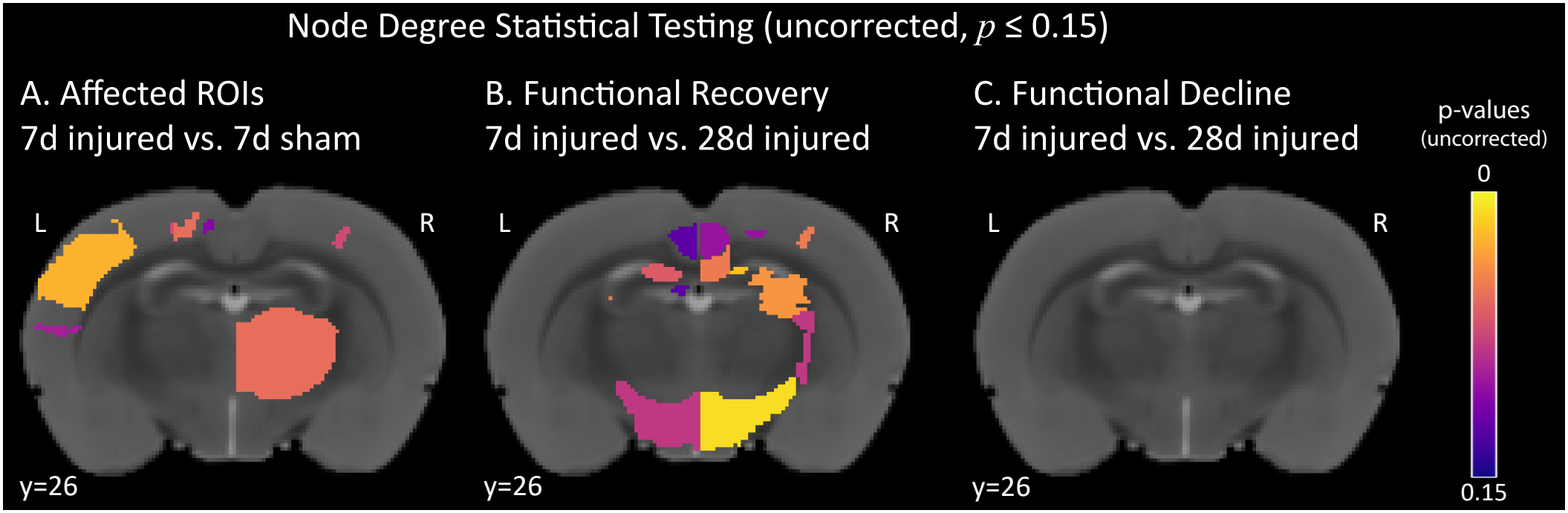
Exploratory ROI-wise maps for node degree showing uncorrected *p*-values up to 0.15. (A) Mann-Whitney U comparison of injury and sham at 7 days. (B, C) One-sided Wilcoxon signed-rank comparisons of 7 and 28 days.

